# *C. elegans* exploits bacterial osmoadaptation for its own protection

**DOI:** 10.64898/2026.12.11.773366

**Authors:** Woo Kyu Kang, Mark J. Alkema

## Abstract

Animals adapt to osmotic stress by accumulating organic osmolytes, but the contribution of diet to these protective osmolyte pools remains poorly understood. Here, we show *Caenorhabditis elegans* is substantially more resistant to osmotic stress when raised on *Escherichia coli* K-12 strains than animals raised on the standard laboratory diet *E. coli* OP50. Unlike OP50, K-12 strains accumulate betaine during osmotic stress, and loss of bacterial betaine accumulation abolishes this protection. The conserved transporter SNF-3 mediates dietary betaine uptake and is induced by hypertonic stress in osmoregulatory tissues. Although glycerol has long been considered the principal osmolyte in *C. elegans*, dietary betaine suppresses hypertonic stress-induced expression of the glycerol biosynthetic gene *gpdh-1* and restores stress resistance even in animals deficient in glycerol synthesis. Betaine supplementation also suppresses protein aggregation during hypertonic stress, an effect not observed with glycerol supplementation. Reliance on OP50 as the standard laboratory diet may therefore have obscured the contribution of betaine to *C. elegans* osmoadaptation. These findings illustrate how animals can exploit the stress-induced metabolic responses of organisms in their diet to supplement their own defenses.

**Highlights:**

- *C. elegans* exploits bacterial betaine to enhance osmotic-stress resistance
- SNF-3 mediates dietary betaine accumulation in osmoregulatory tissues
- Betaine supports osmoadaptation independently of glycerol synthesis
- Betaine, but not glycerol, suppresses stress-induced protein aggregation

## Introduction

Organisms must adapt to changing environmental conditions to maintain cellular and physiological homeostasis. Osmotic fluctuations alter intracellular water content, cell volume, and ionic strength and thereby affect nearly every aspect of cellular function, including membrane organization, enzyme activity, metabolism, and protein folding^1–3^. Maintaining osmotic homeostasis is therefore essential for survival under conditions that challenge water balance, including salinity fluctuations, desiccation, heat, and freezing. Osmoadaptation has consequently shaped physiology and ecological diversification across diverse forms of life^4–7^.

A central strategy for osmoadaptation across bacteria, fungi, plants, fishes, invertebrates, and mammals is the accumulation of organic osmolytes^7–9^. These small compatible solutes, which include betaine, glycerol, trehalose, and proline, can accumulate to high intracellular concentrations without disrupting normal biological reactions^10,11^. By balancing osmotic pressure while limiting the toxic accumulation of intracellular ions, osmolytes help preserve cellular function during osmotic stress. Many osmolytes also stabilize protein conformation and preserve enzyme activity across a wide range of concentrations^12,13^.

Organisms can accumulate osmolytes through both endogenous synthesis or transporter-mediated uptake from external or dietary sources^11,14^. Yet it remains unclear what determines the supply of dietary osmolytes, how animals acquire them during osmotic stress, and to what extent dietary uptake can substitute for endogenous synthesis^11,14,15^. Furthermore, while osmolytes can serve similar roles in restoring osmotic balance^9,15^ it remains largely unclear whether they differ in their physiological effects and their ability to preserve proteostasis *in vivo*^13^.

The nematode *Caenorhabditis elegans* has been used extensively to define the physiological and molecular mechanisms of animal osmoadaptation. Hyperosmotic stress causes rapid water loss and body shrinkage and disrupts protein homeostasis, locomotion, development, and survival^16–20^. In nature, *C. elegans* thrives in microbe-rich environments, such a decaying plant material, where it encounters fluctuating conditions and feeds on diverse bacterial communities^21^. Previous studies identified glycerol as the major osmolyte in *C. elegans* and showed that osmotic stress induces expression of the glycerol-3-phosphate dehydrogenase gene *gpdh-1*, promoting glycerol accumulation^16,22^. However, these studies have largely relied on animals raised on the standard laboratory food strain *E. coli* OP50. Here, we show that *C. elegans* raised on *E. coli* K-12 strains are substantially more resistant to osmotic stress than those raised on OP50. Unlike OP50, K-12 strains accumulate betaine in response to osmotic stress, and loss of bacterial betaine accumulation abolishes the increased resistance conferred by the K-12 diet. The reliance on OP50 as the standard laboratory diet may therefore have obscured the contribution of betaine to *C. elegans* osmoadaptation. We find that *C. elegans* takes advantage of an osmoadaptive response of its bacterial diet, using betaine accumulated for bacteria protection to enhance its own resistance to osmotic stress. In the animal, uptake of bacterially accumulated betaine requires the SNF-3/BGT1 transporter which is induced by osmotic stress in the hypodermis and excretory canal. Dietary betaine suppresses hypertonic stress-induced expression of the glycerol biosynthetic gene *gpdh-1* and restores stress resistance even in animals deficient in glycerol synthesis. Betaine supplementation also suppresses protein aggregation during hypertonic stress, an effect not observed with glycerol. Together, our findings reveal a previously unrecognized osmoregulatory mechanism through which an animal exploits the adaptive metabolism of its microbial diet to support both osmotic homeostasis and proteostasis.

## Results

### *C. elegans* adaptation to hypertonic stress is dependent on its bacterial diet

Under standard laboratory conditions, *C. elegans* is typically cultured on agar plates containing 50 mM NaCl, and a lawn of *E. coli* OP50 as its food source. Upon transfer to high-salt conditions (300 mM NaCl), animals rapidly shrink, consistent with water efflux, and become immobile. They subsequently recover body volume and locomotor activity (Movie S1), reflecting the activation of adaptive osmoprotective mechanisms^16^. To systematically assess adaptation to hypertonic stress, we exposed embryos to increasing concentrations of NaCl (Figure 1A). Embryos hatched even at high NaCl concentrations, but larval development was progressively impaired as salinity increased (Figures 1A-C), consistent with previous reports^16,23^. At 300 mM NaCl (mild osmotic stress), larval development was markedly reduced (Figures 1A-C), whereas at 500 mM NaCl (strong osmotic stress), embryos hatched but arrested at the L1 larval stage (Figures 1A-C). To determine whether these arrested remained viable, we transferred them to regular NGM plates containing 50 mM NaCl. After 24 h of exposure to 500 mM NaCl, approximately 60% resumed development, whereas only approximately 10% resumed development after 48 h (Figure S3).

**Figure 1:**
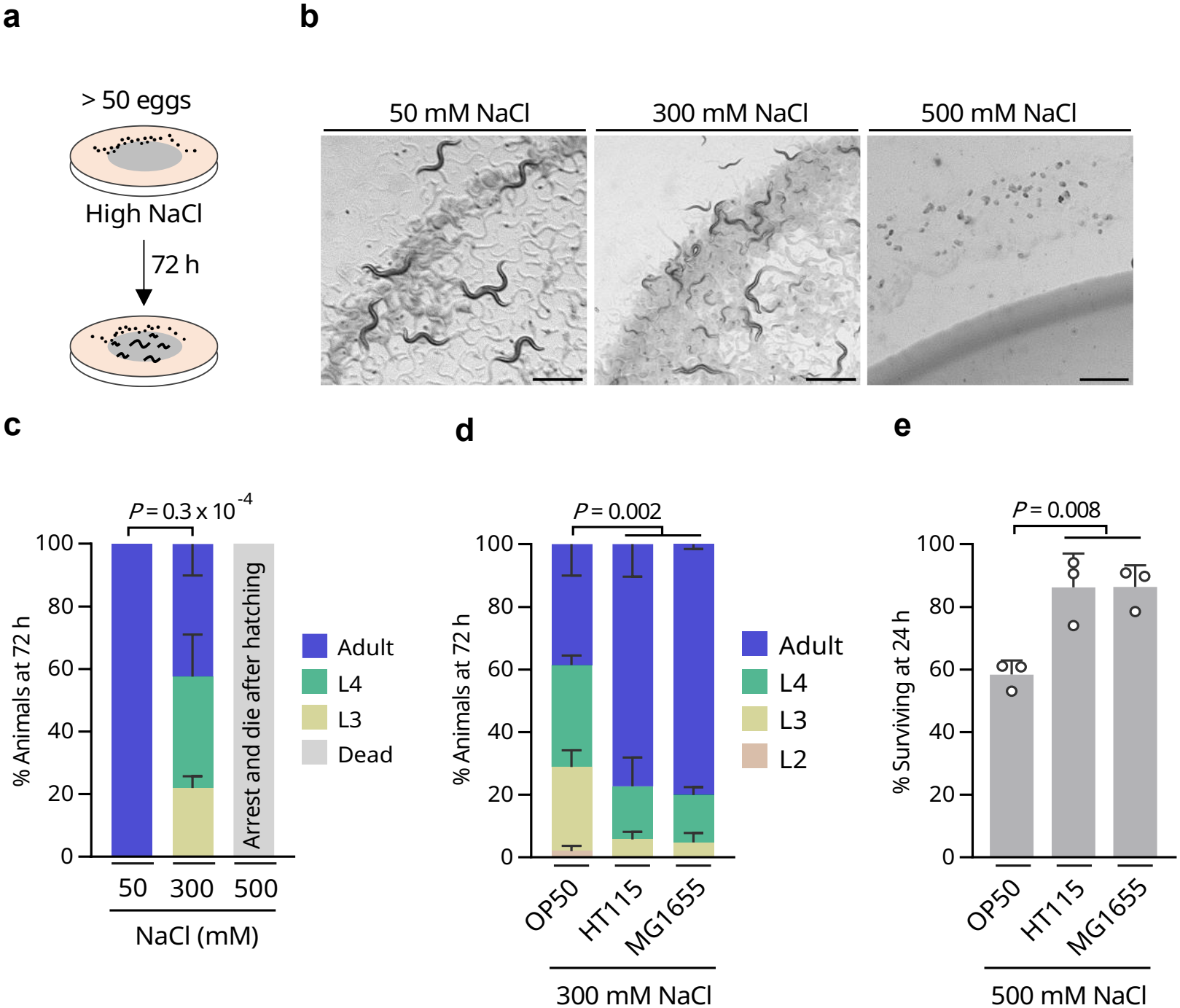
*C. elegans* adaptation to hypertonic stress is dependent on its bacterial diet. **a,** Experimental design for assessing development under hypertonic stress. Embryos were cultured on NGM plates containing the indicated NaCl concentrations and seeded with *E. coli*. Developmental stage distributions were determined after 72 h. **b,** Representative images of wild-type animals raised on *E. coli* OP50 for 72 h at 50 mM, 300 mM, or 500 mM NaCl (at least 8 independent trials). Scale bar, 1 mm. **c,** Developmental stage distribution of wild-type animals raised on *E. coli* OP50 at the indicated NaCl concentrations. **d,** Developmental stage distribution of wild-type animals raised on *E. coli* OP50, HT115, or MG1655 at 300 mM NaCl. **e,** Survival of wild-type animals raised on *E. coli* OP50, HT115, or MG1655 for 24 h at 500 mM NaCl. Animals were then transferred to standard NGM plates (50 mM NaCl) seeded with the same bacterial strain, and survival was assessed 24 h later. All quantified data are from at least three independent experiments. Data are mean ± s.d. Statistical significance was determined by two-way ANOVA with Dunnett’s multiple-comparisons test in **c** and **d**, and one-way ANOVA with Dunnett’s multiple-comparisons test in **e**.

During these experiments, we unexpectedly found that the bacterial diet strongly affected the response to hypertonic stress. When embryos were exposed at 300 mM NaCl on the *E. coli* K-12 strain HT115, commonly used for RNAi-mediated gene knockdown^24^, progressed further through development than embryos on OP50 (Figure 1D). HT115 also increased larval survival at 500 mM NaCl with ∼80% of the larvae remaining viable after 24 h (Figure 1E). The wild-type *E. coli* K-12 strain MG1655 similarly improved larval development and survival under hypertonic conditions (Figures 1D and 1E). These findings demonstrate that osmotic stress resistance in *C. elegans* is not solely an intrinsic property of the animal but that dietary microbes shape host osmoadaptation.

### OP50 fails to accumulate betaine in response to osmotic stress

Why do *C. elegans* raised on an *E. coli* K12 diet exhibit increased hypertonic stress resistance? Because bacterial diets differ in metabolic composition, we hypothesized that K-12 strains provide an osmoprotective metabolite that is absent or less abundant in OP50. Previous metabolomic studies have shown that *E. coli* K-12 strains contain higher levels of betaine than OP50^25,26^. Betaine is a major organic osmolyte that contributes to bacterial osmoadaptation^2,27^ raising the possibility that bacterial betaine availability influences host resistance to osmotic stress.

We first compared the growth of OP50 and K-12 strains in LB medium supplemented with increasing concentrations of NaCl. The K-12 strain grew substantially better than OP50 at elevated NaCl concentrations and, in contrast to OP50 continued growth at 500 mM NaCl (Figure 2A). These results indicates that K-12 strains are better able than OP50 to adapt to high-salt conditions. In *E. coli*, adaptation to hypertonic stress depends in part on the accumulation of betaine by uptake transporters and biosynthetic pathways (Figure 2D)^11,27^. To examine whether the difference in salt resistance reflected betaine dependent osmoprotection, we analyzed the MKH13 K-12 mutant strain, which lacks both the betaine transport and biosynthesis genes (Figure 2D)^28^. The MKH13 mutant was highly sensitive to salt and, like OP50, failed to grow in LB medium containing 500 mM NaCl (Figure 2A).

**Figure 2:**
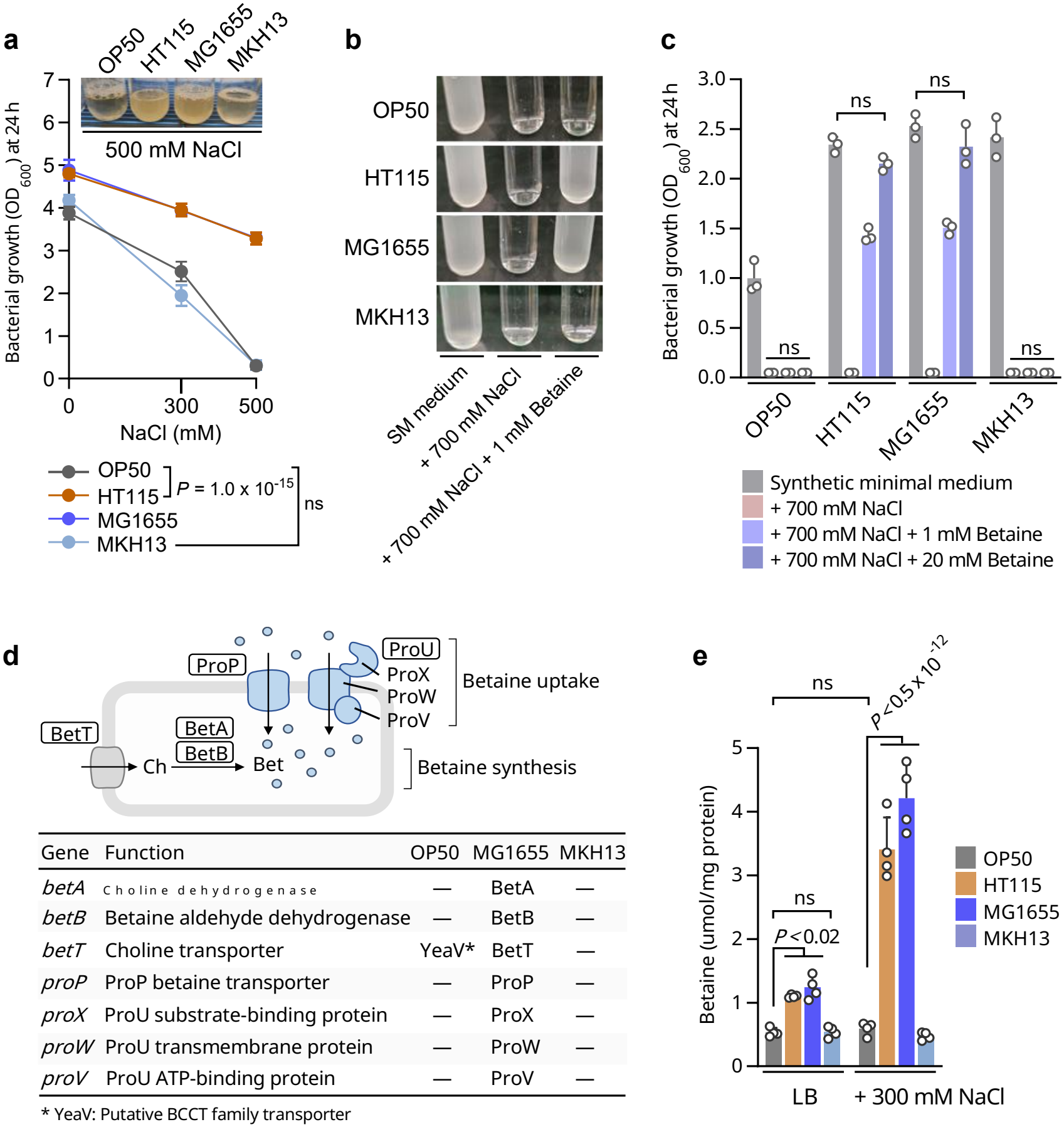
*E. coli* OP50 strain lacks the capacity to accumulate betaine under hypertonic stress. **a,** Growth of *E. coli* OP50, HT115, MG1655, and MKH13 after 24 h in LB medium containing the indicated NaCl concentrations. Insets show representative growth images of bacterial growth at 500 mM NaCl. **b,** Representative images of *E. coli* OP50, HT115, MG1655, and MKH13 after 24 h in synthetic minimal medium with the indicated concentrations of NaCl and betaine. **c,** Growth of *E. coli* OP50, HT115, MG1655, and MKH13 after 24 h under conditions shown in b. **d,** Top: Pathway for betaine uptake and biosynthesis in *E. coli*. Bottom: BLAST analysis of *E. coli* genomes showing the absence (-) of homologous genes required for betaine uptake and biosynthesis in OP50 and MKH13. **e,** Betaine levels in *E. coli* OP50, HT115, MG1655, and MKH13 after 24 h in LB medium with or without 300 mM NaCl. All quantified data are from at least three independent experiments. Data are mean ± s.d. Statistical significance was determined by two-way ANOVA with Tukey’s multiple-comparisons test in **a**, Dunnett’s multiple-comparisons test in **c**, and Šídák’s multiple-comparisons test in **e**.

The similar salt sensitivity of OP50 and MKH13 raised the possibility that OP50 is also defective in betaine-dependent osmoadaptation. Because the MKH13 strain lacks betaine uptake systems, it cannot use exogenous betaine for osmoprotection and therefore cannot grow under high-salt conditions even when betaine is provided^28^. We next tested whether OP50 was similarly unable to use exogenous betaine for osmoprotection. To avoid potential confounding effects from osmoprotective compounds present in complex LB medium (Figure S1A), we cultured OP50, HT115, MG1655, and the MKH13 strains in synthetic minimal medium containing 0.7 M NaC1, with or without betaine supplementation. In the absence of exogenous betaine, none of the strains showed detectible growth under these conditions (Figures 2B and 2C). Betaine supplementation restored growth of HT115 and MG1655 but failed to do so in OP50 and the MKH13 (Figures 2B, 2C and S1B). These findings indicate that OP50, like MKH13, is unable to use exogenous betaine for osmoprotection, consistent with a defect in betaine uptake.

We next examined whether OP50 can synthesize and accumulate betaine in response to osmotic stress through endogenous synthesis. We measured intracellular betaine levels in strains grown in LB medium with or without 300 mM NaCl. Under normal conditions, betaine levels in OP50 were comparable to those in the MKH13, whereas HT115 and MG1655 contained approximately two-fold higher betaine levels (Figure 2E), consistent with previous metabolomic studies^25,26^. Exposure to 300 mM NaCl, did not significantly increase in intracellular betaine in OP50 or MKH13. In contrast, HT115 and MG1655 accumulated betaine, reaching levels approximately six- to seven-fold higher than those in OP50 under the same high-salt conditions (Figure 2E). Thus, unlike K-12 strains, OP50 lacks functional fails to accumulate betaine in response to hypertonic stress.

We next examined the genetic basis for the inability of OP50 to accumulate betaine. Analysis of the OP50 genome failed to identify homologs of the betaine uptake systems (ProP and ProU) and betaine biosynthesis enzymes (BetA and BetB) (Figure 2D). Thus, OP50 lacks the genetic machinery required for betaine accumulation. Together, these findings indicate that OP50 lacks the major pathways required for betaine uptake and biosynthesis, explaining its inability to accumulate betaine and its increased sensitivity to hypertonic stress.

### Microbial betaine confers host resistance to osmotic stress

We next examined whether differences in bacterial betaine accumulation influence osmoadaptation in the host. Under basal conditions animals fed the betaine-deficient MKH13 strain developed normally compared to those fed wild-type K-12 strain (Figure 3A). Under hypertonic stress, however, MKH13 failed to confer the enhanced developmental adaptation and survival observed with wild-type K-12 diets (Figure 3B-C). These findings indicate that the capacity of K-12 bacteria to accumulate betaine is required for their protective effect on the host.

**Figure 3:**
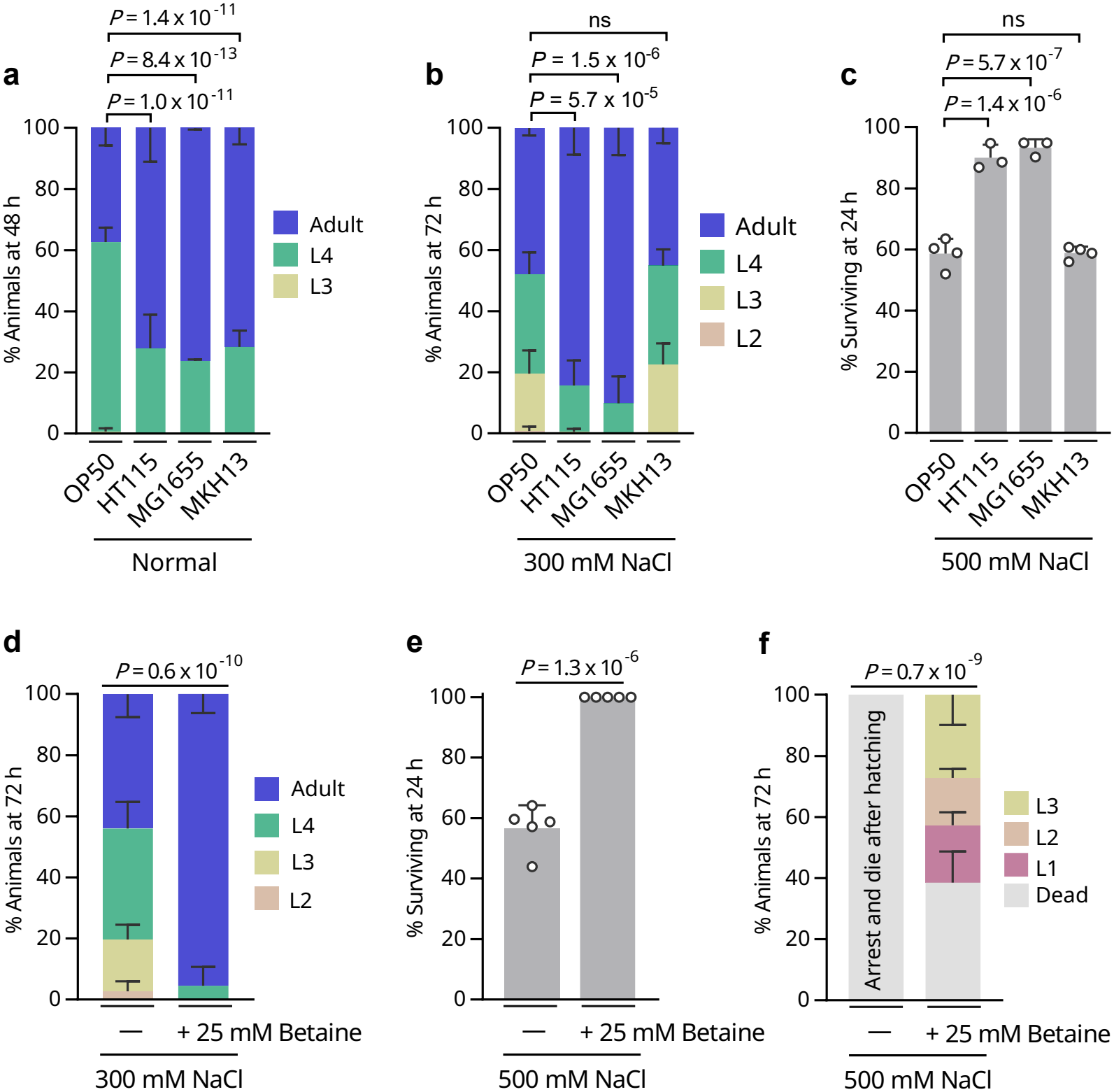
Microbial betaine improves *C. elegans* osmoadaptation. **a-b,** Developmental stage distribution of wild-type animals raised on *E. coli* OP50, HT115, MG1655, or MKH13 under (**a**) standard conditions (50 mM NaCl) and (**b**) 300 mM NaCl after 72 h. **c,** Survival of wild-type animals raised on *E. coli* OP50, HT115, MG1655, or MKH13 after 24 h at 500 mM NaCl. **d,** Developmental stage distribution of wild-type animals raised on *E. coli* OP50 with or without 25 mM betaine at 300 mM NaCl. **e,** Survival of wild-type animals fed *E. coli* OP50 with or without 25 mM betaine after 24 h at 500 mM NaCl. **f,** Developmental stage distribution of wild-type animals raised on *E. coli* OP50 with or without 25 mM betaine at 500 mM NaCl after 72 h. All quantified data are from at least three independent experiments. Data are mean ± s.d. Statistical significance was determined by two-way ANOVA with Dunnett’s multiple-comparisons test in **a** and **b**, one-way ANOVA with Dunnett’s multiple-comparisons test in **c**, two-way ANOVA with Šídák’s multiple-comparisons test in **d** and **f**, and an unpaired two-tailed Student’s t test in **e**.

We then tested whether exogenous betaine was sufficient to confer osmotic-stress resistance to animals fed OP50. Betaine supplementation markedly improved larval development under mild hypertonic stress (Figure 3D) and rescued L1 survival under strong hypertonic stress after 24 h (Figure 3E). Whereas progeny of OP50-fed animals predominantly arrested at the L1 larval stage under high-salt conditions, approximately 60% progressed to later stages when supplemented with betaine (Figure 3F).

Betaine also protected against non-ionic osmotic stress, improving embryonic survival in 0.8 M sucrose (Figure S2A), indicating that its osmoprotective function is not restricted to ionic stress. Betaine supplementation also increased resistance to oxidative stress but did not improve survival under heat stress (Figures S2B and S2C), suggesting that betaine protects against a subset of environmental stressors. Together, these findings demonstrate that *C. elegans* exploits an osmoadaptive response of its bacterial diet, using bacterially accumulated betaine to enhance its own resistance to osmotic stress.

### Betaine acts as an osmolyte in *C. elegans*

Previous studies have shown that *C. elegans* responds to hypertonic stress by increasing glycerol synthesis through upregulation of the glycerol-3-phosphate dehydrogenase genes, *gpdh-1* and *gpdh-2*^16,22^. Consistent with these findings, *Pgpdh-1*::*GFP* expression was barely detectable in worms fed OP50 under normal conditions but was strongly induced upon exposure to 300 mM NaCl (Figures 4A and 4B). This induction of the *Pgpdh-1*::*GFP* reporter was abolished by supplementation with 25 mM betaine (Figures 4A and 4B). Similarly, hypertonic-stress induced *Pgpdh-1::GFP* expression was significantly reduced in animals raised on the K-12 strain compared to OP50, whereas the betaine-deficient MKH13 strain did not reduce reporter expression (Figures 4C and 4D). These results indicate that the availability of dietary betaine reduces the requirement for activation of the glycerol biosynthetic response during osmotic stress.

**Figure 4:**
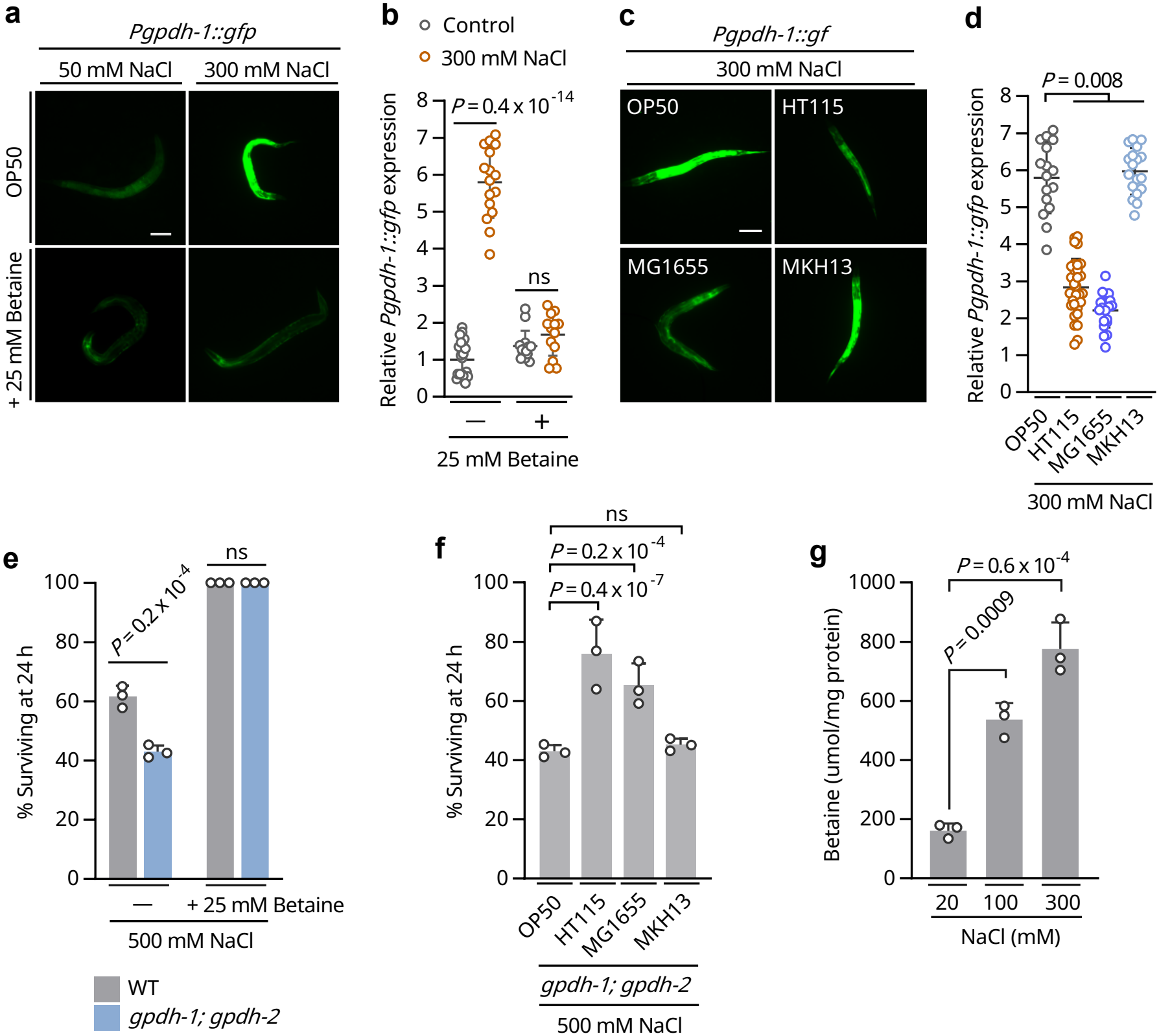
Betaine supports osmotic-stress resistance independently of glycerol synthesis. **a,** Representative fluorescence images of *Pgpdh-1::gfp* animals raised on *E. coli* OP50 with or without 25 mM betaine after 24 h exposure to 50 mM and 300 mM NaCl (three independent experiments, >13 animals per condition). Scale bars, 50 μm. **b,** Quantification of *Pgpdh-1::gfp* fluorescence under the conditions described in (a). **c,** Representative fluorescent images of *Pgpdh-1::gfp* animals fed *E. coli* OP50, HT115, MG1655, or MKH13 after 24 h at 300 mM NaCl (three independent experiments, >16 animals per condition). Scale bars, 50 μm. **d,** Quantification of *Pgpdh-1::gfp* fluorescence under the conditions described in (c). **e,** Survival of *gpdh-1(ok1558); gpdh-2(ok1733)* double mutants raised on *E. coli* OP50, HT115, MG1655, or MKH13 after 24 h at 500 mM NaCl. **f,** Survival of wild-type and *gpdh-1(ok1558); gpdh-2(ok1733)* double mutants fed *E. coli* OP50 ± 25 mM betaine after 24 h at 500 mM NaCl. **g,** Betaine levels in wild-type animals raised on *E. coli* OP50 after 24 h at the indicated NaCl concentrations. All quantified data are from at least three independent experiments. Data are mean ± s.d. Statistical significance was determined by two-way ANOVA with Tukey’s multiple-comparisons test in **b, e,** and **f** and one-way ANOVA with Tukey’s multiple-comparisons test in **d** and **g**.

We next asked whether betaine could substitute for glycerol in protecting animals from osmotic stress. To test this, we examined *gpdh-1*; *gpdh-2*, double mutants which are defective in glycerol synthesis and hypersensitive to osmotic stress. Interestingly, betaine supplementation fully rescued survival in *gpdh-1; gpdh-2* mutants under hypertonic stress, to a similar extent as in wild-type animals (Figure 4E). Similarly, *gpdh-1; gpdh-2* mutants fed K-12 strains exhibited significantly increased survival compared to those fed OP50, whereas the betaine-deficient MKH13 strain provided no protective effect (Figure 4F). These findings demonstrate that betaine confers osmotic stress resistance independently of glycerol synthesis and can function as an alternative organic osmolyte in *C. elegans*.

To determine whether *C. elegans* accumulates betaine during hypertonic stress, we measured intracellular betaine levels in synchronized young adults. Animals raised on OP50 at 20 mM NaCl contained 162 ± 20 nmol betaine/mg protein. After 24 h at 100 or 300 mM NaCl, betaine levels increased 3.3- and 4.8-fold reaching 539 ± 48 and 775 ± 74 nmol/mg protein respectively (Figure 4G) indicating that *C. elegans* actively accumulates betaine in response to hypertonic stress. These findings identify betaine as an important organic osmolyte in *C. elegans* and suggest that its role in osmoadaptation has been obscured by the widespread use of betaine-deficient OP50 as the standard laboratory diet.

### SNF-3 is required for betaine accumulation and osmoadaptation in *C. elegans*

In mammals, cell can accumulate extracellular betaine in response to osmotic stress through the betaine/GABA transporter BGT1^29–32^. The *C. elegans* ortholog of the mammalian BGT1 is the betaine-selective transporter SNF-3^33^. We found that *snf-3* mutants were significantly more sensitive to hypertonic stress than wild-type animals, exhibiting increased developmental delay at 300 mM NaCl (Figure 5A) and reduced survival following exposure to 500 mM NaCl (Figure 5B). Whereas dietary betaine supplementation fully restored hypertonic stress resistance in wild-type animals, it failed to rescue both the developmental and survival defects in *snf-3* mutants (Figures 5A and 5B). Similarly, the developmental rescue normally observed with betaine supplementation at 500 mM NaCl was completely abolished in *snf-3* mutants (Figure S4) indicating that SNF-3 is required for betaine-dependent osmoadaptation.

**Figure 5:**
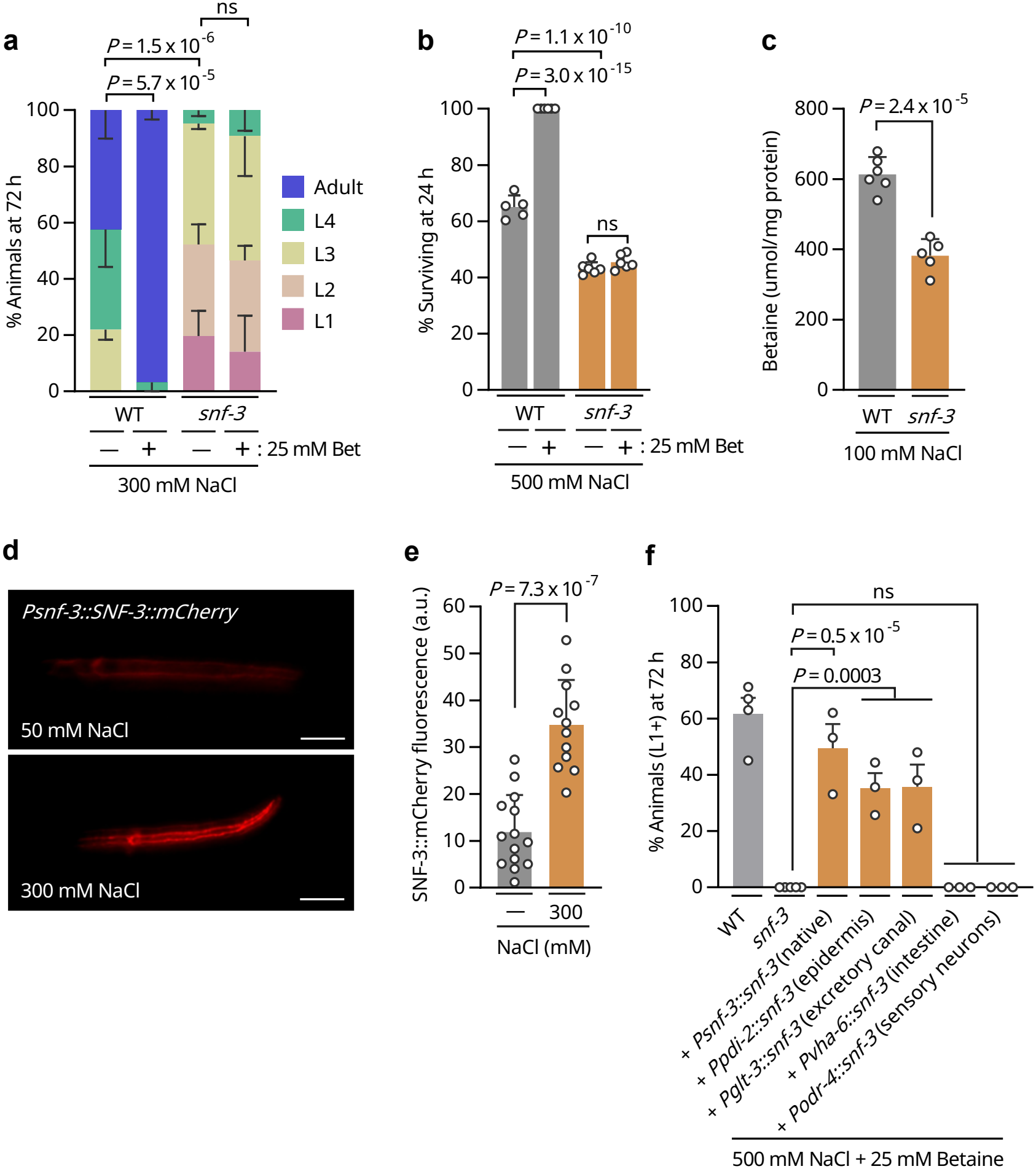
*snf-3* is required for betaine uptake under hypertonic stress. **a,** Developmental stage distribution of wild-type and *snf-3(ox354)* mutants fed *E. coli* OP50 with or without 25 mM betaine at 300 mM NaCl. **b,** Survival of wild-type and *snf-3(ox354)* mutants fed *E. coli* OP50 with or without 25 mM betaine after 24 h at 500 mM NaCl. **c,** Betaine levels in wild-type and *snf-3(ox354)* mutants fed *E. coli* OP50 after 24 h at 100 mM NaCl. **d,** Representative fluorescence images of *Psnf-3::SNF-3::mCherry* animals after 24 h exposure to 50 mM and 300 mM NaCl (three independent experiments with >12 animals per condition). Scale bar, 50 μm. **e,** Quantification of *Psnf-3::SNF-3::mCherry* fluorescence under conditions described in **d**. **f,** Percentage of *snf-3(ox354)* mutants expressing *snf-3* cDNA under the control of the *Psnf-3* (endogenous), *Ppdi-2* (hypodermis), *Pglt-3* (excretory canal), *Pvha-6* (intestine), or *Podr-4* (sensory neurons) promoter that developed beyond the L1 stage after 72 h at 500 mM NaCl. Animals were cultured on *E. coli* OP50 with or without 25 mM betaine. All quantified data are from at least three independent experiments. Data are mean ± s.d. Statistical significance was determined by two-way ANOVA with Dunnett’s multiple-comparisons test in **a**, two-way ANOVA with Tukey’s multiple-comparisons test in **b**, an unpaired two-tailed Student’s t test in **c** and **e**, and one-way ANOVA with Dunnett’s multiple-comparisons test in **f**.

To determine whether SNF-3 is required for betaine accumulation, we measured intracellular betaine levels in wild-type and *snf-3* mutant animals under hypertonic stress. Betaine levels were significantly reduced in *snf-3* mutans compared to wild-type animals (Figure 5C), indicating that SNF-3 is required for betaine uptake.

Because osmolyte accumulation is typically regulated through transporter expression^14,27^, we next asked whether *snf-3* is induced by hypertonic stress. In transgenic animals expressing a *Psnf-3::SNF-3::mCherry* reporter, fluorescence increased approximately three-fold following 24 h exposure to 300 mM NaCl (Figures 5D and 5E), consistent with published RNA-seq data showing induction of *snf-3* under hyperosmotic conditions^23^. Reporter induction was most prominent in the hypodermis and excretory canal (Figure 5D), suggesting that these tissues are major sites of betaine uptake during osmotic stress.

Consistent with this expression pattern, *snf-3* is expressed in the hypodermis, excretory canal, and some sensory neurons, but not in the intestine^33^. To determine where SNF-3 functions in osmoadaptation, we performed cell-specific rescue experiments. Expression of *snf-3* under its native promoter or in the hypodermis (*Ppdi-2*), or excretory canal (*Pglt-3*), restored betaine-dependent developmental rescue in *snf-3* mutants (Figure 5F). In contrast, *snf-3* expression in sensory neurons (*Podr-4*) or intestine (*Pvha-6*) failed to rescue the phenotype (Figure 5F). Together, these findings identify SNF-3 as the transporter required for betaine uptake during hypertonic stress and establish the hypodermis and excretory canal as the primary sites of betaine-dependent osmoadaptation in *C. elegans*.

### Betaine links osmoadaptation to protection against protein aggregation

Hyperosmotic stress not only disrupts cellular water balance but also creates an unfavorable environment for protein folding that promotes protein misfolding and aggregation^19,20^. In *C. elegans*, osmotic stress induces rapid and irreversible protein misfolding and aggregation^19,20,34^. Organic osmolytes can stabilize protein structure *in vitro*^12,13^, raising the possibility that their accumulation during osmotic stress serves a dual function by restoring osmotic balance and protecting the cellular proteome. However, whether osmolytes protect against stress induced protein aggregation *in vivo* remains largely unclear. To determine whether betaine protects the proteome during osmotic stress, we first examined the accumulation of endogenous detergent-insoluble proteins in *C. elegans*. Animals were exposed to 400 mM NaCl for 24 h with or without 25 mM betaine or glycerol, and total and detergent-insoluble protein fractions were analyzed by SDS-PAGE. Under standard conditions, detergent-insoluble proteins were present at low levels and were not significantly affected by either osmolyte (Figures 6A and 6B). In contrast, exposure 400 mM NaCl markedly increased the accumulation of detergent-insoluble proteins (Figures 6A and 6B), consistent with previously reports^19,20^. Betaine supplementation significantly reduced this increase, whereas glycerol had no significant effect (Figures 6A and 6B). These findings suggest that betaine and glycerol are not functionally equivalent in protecting proteostasis: although both support osmoadaptation, only betaine limited osmotic stress-induced protein insolubility.

**Figure 6:**
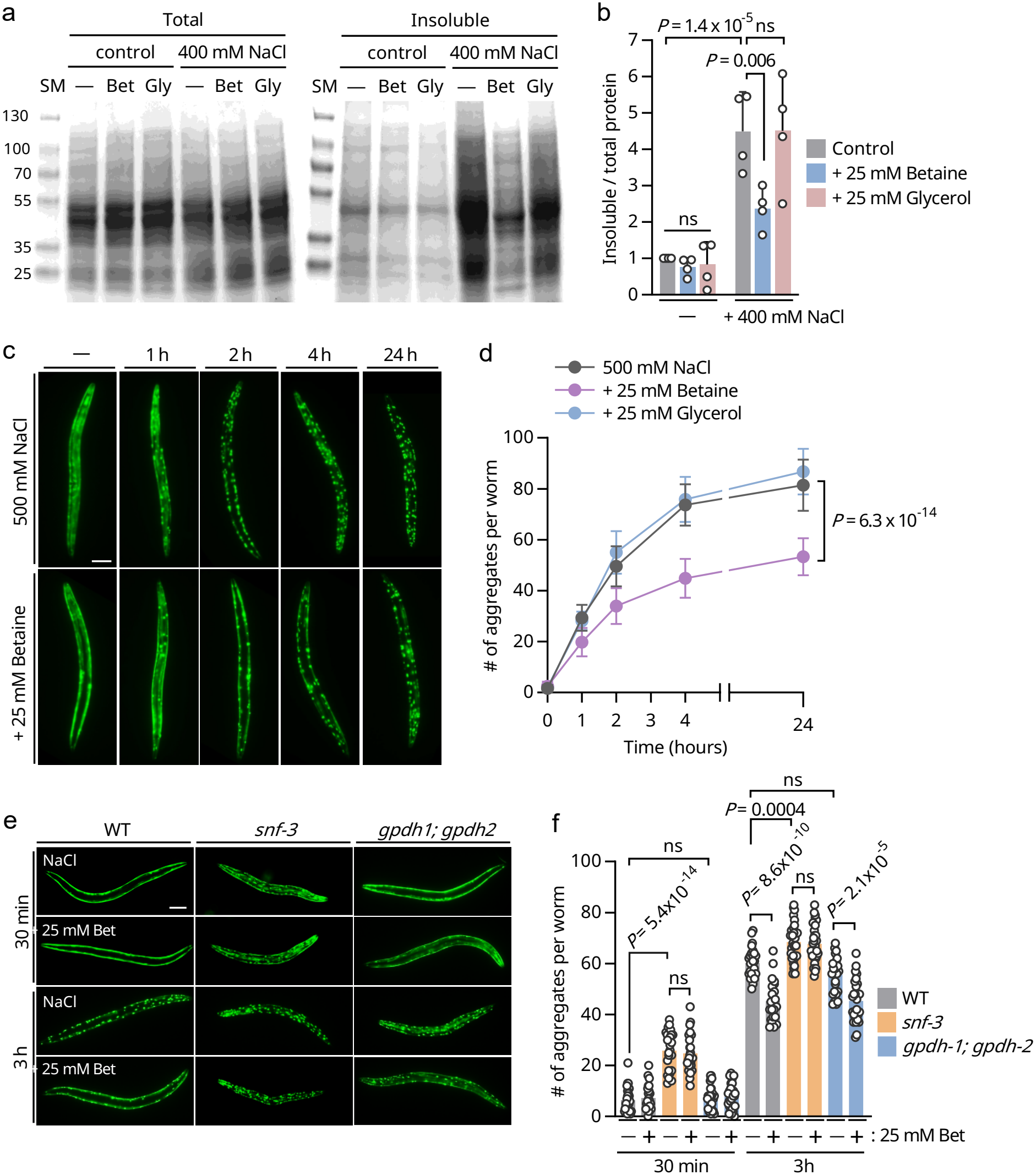
Betaine prevents osmotic stress-induced protein aggregation. **a,** Representative Coomassie-stained SDS-PAGE gels showing total and detergent-insoluble protein fractions from *C. elegans* exposed to control conditions or 400 mM NaCl for 24 h in the absence or presence of 25 mM betaine (Bet) or glycerol (Gly). **b,** Quantification of detergent-insoluble protein accumulation relative to total protein, determined by densitometric analysis of Coomassie-stained gels. Insoluble-to-total protein intensity ratios were normalized to the untreated control group. **c,** Representative fluorescence images of PolyQ35-YFP aggregates in the body-wall muscle of wild-type animals fed *E. coli* OP50 with or without 25 mM betaine at the indicated time after exposure to 500 mM NaCl. Representative images from one of three independent experiments (>11 animals per condition). Scale bars, 100 μm. **d,** Quantification of PolyQ35-YFP aggregates in wild-type animals raised on *E. coli* OP50 with or without 25 mM betaine or 25 mM glycerol at the indicated time after exposure to 500 mM NaCl. **e,** Representative fluorescence images of PolyQ35-YFP aggregates in wild-type, *snf-3(ox354)*, and *gpdh-1(ok1558); gpdh-2(ok1733)* mutants fed *E. coli* OP50 with or without 25 mM betaine after 30 min and 3 h of exposure to 500 mM NaCl. Scale bars, 200 μm. **f,** Quantification of PolyQ35-YFP aggregates under the conditions described in **e**. All quantified data are from at least three independent experiments. Data are mean ± s.d. Statistical significance was determined by two-way ANOVA with Tukey’s multiple-comparisons test in **b, d** and **f**.

To examine whether betaine also protects against protein aggregation *in vivo*, we used transgenic animals expressing a polyglutamine-YFP reporter (Q35-YFP) in body wall muscles^34^. Polyglutamine-containing proteins, which are associated with neurodegenerative disorders such as Huntington’s disease, are prone to aggregation and provide a well-established model for monitoring aggregate formation in living animals^35–38^. Under standard conditions, Q35-YFP was diffusely distributed in the body-wall muscle cells in young adults (Figure 6C). However, exposure to 500 mM NaCl triggered rapid aggregate formation within 1 h, with aggregate numbers increasing over time and reached a plateau after 4 h (Figures 6C and 6D), consistent with previous reports. Supplementation with 25 mM betaine significantly reduced Q35-YFP aggregation whereas 25 mM glycerol had no detectable effect (Figures 6C and 6D). Together, these findings support a distinct role for betaine in protecting cellular proteostasis *in vivo* under hyperosmotic stress.

We next asked whether this protection requires intracellular betaine accumulation. Under hyperosmotic conditions, *snf-3* mutants, which are impaired in betaine uptake, exhibited markedly accelerated Q35-YFP aggregation compared to wild-type animals (Figures 6E and 6F), consistent with reduced intracellular betaine levels (Figure 5C). In contrast, *gpdh-1; gpdh-2* double mutants, which are deficient in glycerol synthesis, exhibited aggregation levels comparable to wild-type animals (Figures 6E and 6F). Betaine supplementation suppressed Q35-YFP aggregation in wild-type and *gpdh-1; gpdh-2* mutants but failed to suppress aggregation in *snf-3* mutants (Figures 6E and 6F). These results show that SNF-3-dependent betaine uptake is required for suppressing protein aggregation under hyperosmotic stress, whereas endogenous glycerol synthesis is not. Together, these identify betaine as a protective osmolyte that links osmoadaptation to the maintenance of protein homeostasis under hyperosmotic stress.

## Discussion

Diet and interactions with environmental microbes are important determinants of animal physiology and can influence how animals respond to environmental stress. In its natural microbe-rich habitat, *C. elegans* feeds on bacteria that both serve as a nutrient source and provide metabolites that influence development, immunity, lifespan, and behavior^39–47^. Betaine is a widely conserved organic osmolyte used by organisms ranging from bacteria to humans to maintain cellular homeostasis during osmotic stress^2^. Here, we show that *C. elegans* exploits the osmoadaptive metabolism of its bacterial diet by acquiring bacterially accumulated betaine to enhance its own osmoadaptation (Figure 7).

**Fig. 7:**
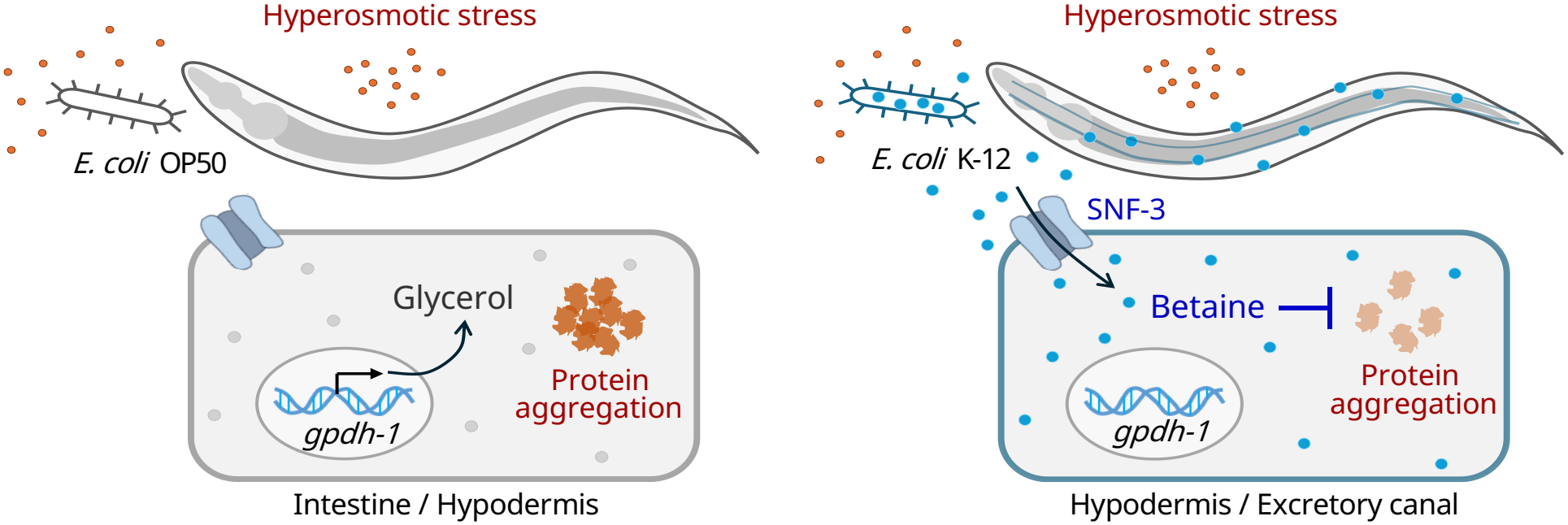
Bacterial betaine supports *C. elegans* adaptation to hypertonic stress. Under hypertonic conditions, *E.coli* K-12 strains accumulate betaine through uptake and and synthesis for bacterial osmoprotection. *C. elegans* acquires this betaine through its diet and takes it up into osmoregulatory tissues via the betaine transporter SNF-3, where it helps restore osmotic balance and protects against protein aggregation (right). When dietary betaine is limited, as on an OP50 diet, *C. elegans* increases endogenous glycerol synthesis to maintain osmotic balance, although glycerol does not provide equivalent protection against protein aggregation (left). Thus, *C. elegans* integrates dietary and endogenous osmolyte pathways to maintain cellular homeostasis during hypertonic stress.

Because bacteria are the natural food source of *C. elegans* and betaine is a widely used bacterial osmolyte^2^, dietary betaine may contribute substantially to osmoadaptation in natural environments. More broadly, the acquisition of stress-protective metabolites through the diet may represent a strategy for animal adaptation to environmental stress. Antarctic krill and copepods acquire UV-absorbing mycosporine-like amino acids (MAAs) from dietary algae to increase their UV tolerance^48,49^. These examples illustrate how animals can acquire metabolites accumulated for protection at a lower level of the food chain and use them to enhance their own tolerance to environmental stress.

The ability of *C. elegans* to withstand hypertonic stress is shaped by the osmoadaptive metabolism of its bacterial diet. Animals raised on *E. coli* K-12 strains are substantially more resistant to hypertonic conditions than animals raised on the standard laboratory diet, OP50. We traced this difference to the ability of K-12 bacteria to accumulate betaine during osmotic stress, a capacity that is deficient in the standard OP50 strain. Loss of bacterial betaine accumulation eliminates the protective effect of the K-12 diet, whereas supplementation of OP50 with betaine restores osmotic-stress resistance. Our results identify SNF-3, an ortholog of the mammalian betaine/GABA transporter BGT1, as a key mediator of betaine accumulation and betaine-dependent osmotic-stress resistance. SNF-3 expression is strongly induced by hypertonic stress in the hypodermis and excretory canal, tissues with established roles in osmotic regulation, barrier function, and water and ion homeostasis^17,50–55^.

Under osmotic stress *snf-3* mutants accumulate less betaine than wild-type animals but their betaine levels are still higher than those in wild-type animals kept under standard conditions (Figures 4G and 5C). This suggests that SNF-3-mediated dietary uptake is not the sole source of betaine in *C. elegans*. Betaine can also be synthesized from choline through two sequential oxidation reactions catalyzed by choline dehydrogenase and betaine aldehyde dehydrogenase^56^. *C. elegans* encodes orthologs of both enzymes, CHDH-1 and ALH-9^42,57^, raising the possibility that *C. elegans* integrates dietary uptake with endogenous synthesis to maintain betaine pools. Beyond its role as an osmolyte, betaine can also serve as a methyl donor for METR-1 in the methionine/S-adenosylmethionine cycle and may act as a neuromodulator through the activation of betaine-gated ion channels^42,57^. Dietary betaine could also influence one-carbon metabolism and the activity of betaine-gated ion channels, although we observed no obvious developmental or behavioral changes in animals maintained on plates supplemented with 25 mM betaine.

Previous studies established glycerol as a major osmolyte in *C. elegans* under standard laboratory conditions^16,22^. Those studies used *E.coli* OP50, which does not accumulate betaine under osmotic stress. We found that dietary betaine strongly suppressed the induction of *gpdh-1* and restored osmotic-stress resistance even in animals deficient in glycerol synthesis. These findings suggest that the availability of dietary betaine shapes how much *C. elegans* relies on endogenous glycerol synthesis for osmoadaptation. In natural environments, where *C. elegans* feeds on diverse bacteria, bacterially accumulated betaine may make a major contribution to osmoadaptation. The widespread use of OP50 may have obscured this role for betaine, illustrating how a standard laboratory diet can mask physiological responses that depend on metabolites supplied by an animal’s natural food. Although betaine and glycerol both support osmoadaptation, they differ in their effects on proteostasis. Hyperosmotic stress creates an unfavorable environment for protein folding and rapidly induces protein aggregation in *C. elegans*^19,20^. Betaine supplementation markedly suppresses stress-induced protein aggregation, whereas glycerol has no obvious protective effect. One explanation may lie in how the two osmolytes interact with protein surfaces. Betaine is a zwitterion that lacks hydrogen-bond donors, whereas glycerol is an uncharged polyol. Biophysical studies suggest that betaine is more strongly excluded from the peptide backbone than glycerol during protein unfolding^58,59^. This difference could favor compact protein formations and limit the formation of aggregation-prone intermediates during hyperosmotic stress. Thus, betaine provides an additional protective function beyond osmotic balance, linking osmoadaptation to proteostasis.

Together, our findings show that *C. elegans* exploits the osmoadaptive metabolism of its bacterial diet to acquire betaine that supports both osmotic homeostasis and proteostasis. An animal’s tolerance to environmental stress can therefore be shaped by the metabolic responses of the organisms it feeds on.

## Supporting information

Supplementary Information_Kang et al

## Acknowledgements

We thank Jeremy T. Florman for generating Movie 1 and Andrea Thackeray for assistance with osmotic-stress resistance assays. We thank Marian Walhout and Todd Lamitina for helpful discussions and comments. We thank Erik Jorgensen for providing the *snf-3(ox354)* strain and *snf-3* tissue-specific rescue constructs, and Erhard Bremer for providing MKH13 strains. Some strains were provided by the Caenorhabditis Genetics Center (CGC), which is funded by the NIH Office of Research Infrastructure Programs (P40 OD010440). This work was supported in part by National Institutes of Health grants R56NS14481 (M.J.A.).

## Methods

### Nematode strains

*Caenorhabditis elegans* strains were maintained using standard culture and molecular biology methods^60,61^. Bristol N2 was used as the wild-type strain. Strains OG119, TJ356, and AM140 were obtained from the Caenorhabditis Genetics Center (CGC), and strain EG6885 was kindly provided by Erik Jorgensen^33^. Unless otherwise indicated, animals were maintained at 22°C on nematode growth medium (NGM) plates seeded with *Escherichia coli* OP50 as the standard laboratory food source.

The strains used in this study were:

N2 (Bristol, wild-type)

OG119 *drIs4 [Pgpdh-1::gfp; Pcol-12::DsRed] IV*

QW2431 *gpdh-1(ok1558) I; gpdh-2(ok1733) III*

EG6885 *snf-3(ox354) II*

QW2278 *snf-3(ox354) II; Ex1099[Psnf-3::snf-3cDNA:mCherry; Punc-122::gfp; pBSK]*

QW2281 *snf-3(ox354) II; Ex1102[Pglt-3::snf-3cDNA:mCherry; Punc-122::gfp; pBSK]*

QW2286 *snf-3(ox354) II; Ex1107[Podr-4::snf-3cDNA:mCherry; Punc-122::gfp; pBSK]*

QW2290 *snf-3(ox354) II; Ex1111[Pvha-6::snf-3cDNA:mCherry; Punc-122::gfp; pBSK]*

QW2292 *snf-3(ox354) II; Ex1113[Ppdi-2::snf-3cDNA:mCherry; Punc-122::gfp; pBSK]*

AM140 *rmIs132[Punc-54::Q35::YFP]*

QW2556 *snf-3(ox354) II; rmIs132[Punc-54::Q35::YFP]*

QW2500 *gpdh-1(ok1558) I; gpdh-2(ok1733) III; rmIs132[Punc-54::Q35::YFP]*

### Bacterial strains

*E. coli* OP50 strain was used as the standard laboratory food source for *C. elegans*. The *E. coli* OP50 and the *E. coli* K-12 strain HT115(DE3) were obtained from the CGC. The wild-type *E. coli* K-12 strain MG1655 and its derivative MKH13 (*ΔbetTIBAΔproPU*), which lacks key genes involved in betaine transport and biosynthesis, were generously provided by Erhard Bremer^28^. All bacterial strains were cultured in LB medium at 37 °C under standard conditions.

### Generation of tissue-specific *snf-3* rescue strains

Tissue-specific *snf-3* rescue strains were generated by standard microinjection^62^. Tissue-specific *snf*-3 rescue constructs (*Psnf-3::snf-3 cDNA:mCherry, Pglt-3::snf-3 cDNA:mCherry, Podr-4::snf-3 cDNA:mCherry, Pvha-6::snf-3 cDNA:mCherry, Ppdi-2::snf-3 cDNA:mCherry*) were kindly provided by E. Jorgensen^33^. Each construct was injected into *snf-3(ox354)* mutant animals at 5 ng/μl together with *Punc-122::gfp* (50 ng/μl) as a co-injection marker and pBSK carrier DNA (145 ng/μl). At least two independent transgenic lines were established and analyzed for each construct.

### Hypertonic stress assays

To assess osmotic stress resistance in *C. elegans*, NGM agar was prepared with defined NaCl concentrations. Standard NGM contains 50 mM NaCl, 1 mM MgSO₄, 1 mM CaCl₂, 13 μM cholesterol, 25 mM KH₂PO₄ (pH 6.0), 2.5 g/L peptone, and 17 g/L agar. Osmolarity was increased by supplementing with NaCl to final concentrations of 50–500 mM. To ensure consistency in water content and solute concentration, media were autoclaved, cooled to ∼55 °C for addition of heat-labile components, poured in parallel, and dried at room temperature in a single layer for 48 h. Plates were wrapped and stored at 4 °C for up to 4 weeks and seeded with *E. coli* OP50 or K12 strains 1 day before use. To ensure an adequate food supply under the high salt condition, bacterial cultures used for experiments at 500 mM NaCl were collected by centrifugation, concentrated 20-fold by resuspension in sterile water containing 500 mM NaCl, and seeded to similar density onto 500 mM NaCl NGM plates.

Synchronized eggs were obtained by allowing ∼30 gravid adults to lay eggs for 4 h on standard NGM plates seeded with *E. coli* OP50 at 20 °C. For developmental assays, at least 50 eggs were transferred to NaCl-supplemented NGM plates (50–500 mM) seeded with *E. coli* OP50 or K-12 derived bacteria and incubated at 20 °C for 72 h. Animals were scored for developmental stage based on vulval morphology and body size. For survival assays, ≥100 synchronized eggs were transferred to NGM plates containing 500 mM NaCl seeded with *E. coli* OP50 or K-12 derived bacteria and incubated for 24 h. All animals, including eggs and larvae, were then transferred to standard NGM plates seeded with the same bacterial strain and allowed to recover for 24 h. Survival was assessed by gentle prodding with a platinum wire; animals that failed to respond were scored as dead. Survival rate was calculated as (number of live animals / total number of animals) × 100.

To assess bacterial growth under osmotic stress, strains were grown overnight in LB broth at 37 °C with shaking (220 rpm), then diluted 1:100 into fresh LB supplemented with 0, 300, or 500 mM NaCl. For betaine supplementation assays, *E. coli* strains were cultured in M9 minimal medium containing 0.7 M NaCl ± 1 or 20 mM betaine. Cultures were grown at 37 °C in shaking incubator, and optical density (OD₆₀₀) was measured after 24 h. M9 minimal medium included: 6 g/L Na₂HPO₄·7H₂O, 3 g/L KH₂PO₄, 0.5 g/L NaCl, 1 g/L NH₄Cl, 2 mM MgSO₄, 0.1 mM CaCl₂, 0.4% glucose, and an amino acid mix (per L: adenine 0.04 g, histidine 0.02 g, methionine 0.02 g, tryptophan 0.02 g, leucine 0.1 g, lysine 0.03 g, aspartic acid 0.1 g, arginine 0.02 g, valine 0.03 g, glutamic acid 0.1 g, serine 0.4 g, threonine 0.2 g, isoleucine 0.03 g, phenylalanine 0.05 g, tyrosine 0.03 g, and uracil 40 mg). All experiments were performed in parallel and repeated independently at least three times with consistent results. Statistical analyses were performed using one-way or two-way ANOVA with Dunnett’s multiple comparison in GraphPad Prism 10.3.1.

### Heat stress assay

Approximately 20 L4-stage animals grown on *E. coli* OP50 were transferred to three NGM plates seeded with *E. coli* OP50 ± 25 mM betaine, resulting in a total of ∼ 60 worms per experiment. The plates were incubated in a single layer at 37°C. Survival was monitored hourly by gently tapping the plates and prodding the animals’ heads and tails with a platinum wire. Animals displaying crawling or head movement were scored as alive, whereas those with no response were considered dead. The survival rate was calculated as (number of alive worms / total number of worms) × 100. The assay was conducted in six biological replicates. Statistical analyses were performed using a two-tailed paired *t*-test in GraphPad Prism 10.3.1.

### Oxidative stress assay

A fresh 10x working solution of H_2_O_2_ was prepared by diluting a 30% (9.8 M) H_2_O_2_ stock in M9 buffer immediately prior to use. Approximately 50-100 L4-stage animals grown on *E. coli* OP50 ± 25 mM betaine were transferred into a 1.5mL Eppendorf tube with M9 buffer and washed three times to remove residual bacteria. The H_2_O_2_ working solution was then added at the indicated final concentrations, resulting in a total reaction volume of 1 ml. The samples were incubated on a rotating mixer for 1 h. Following treatment, the animals were washed three times with M9 buffer and transferred to NGM plates seeded with *E. coli* OP50 with or without 25 mM betaine to recover for 24 h. Survival was assessed by counting the number of live and dead animals. Animals that did not respond to gentle prodding of their heads and tails with a platinum wire were scored as dead. The assay was performed with six biological replicates to ensure reproducibility. Statistical analyses were conducted using a two-tailed paired *t*-test in GraphPad Prism 10.3.1.

### Expression analysis of osmoregulatory genes: imaging and fluorescence quantification

To test the effects of bacterial diet or betaine supplementation on *gpdh-1* expression, synchronized L1-stage animals carrying the *Pgpdh-1::gfp* were prepared by allowing ∼30 gravid adult worms to lay eggs for 1 h at 20 °C on NGM plates seeded with *E. coli* OP50. Adults were then removed, and the eggs were allowed to hatch and develop for 7–8 h to obtain L1 larvae. Larvae were transferred to NGM plates seeded with *E. coli* OP50 with or without 25 mM betaine, *E. coli* HT115, MG1655, or MKH13. After 24 h, animals were immobilized on 2% agarose pads in M9 buffer containing 100 mM sodium azide, and GFP fluorescence was imaged using an AxioImager Z1 epifluorescence microscope (Zeiss). Fluorescence intensity was quantified using ImageJ FIJI software. To examine the transcriptional response of *snf-3* transporter genes to osmotic stress, synchronized L1-stage animals expressing *Psnf-3::SNF-3::mCherry* were transferred to NGM plates containing either 50 mM or 300 mM NaCl. After 24 h, animals were imaged using the same microscopy and image analysis protocols described above.

### Betaine measurement

To determine betaine accumulation in *C. elegans* under osmotic stress, approximately 25,000 synchronized L4-stage animals were exposed to liquid S-complete medium supplemented with *E. coli* OP50 and with 20, 100, or 300 mM NaCl for 24 h. Following exposure, animals were harvested and washed three times with M9 buffer adjusted to the corresponding NaCl concentrations (20, 100, or 300 mM) to match the osmolarity of the culture medium. Worms were then resuspended in methanol and lysed by sonication using an ultrasonic processor (Misonix, XL2020; 3 min total, 30 sec on/30 sec off cycles at 20% power) in an ice-water bath. Lysates were centrifuged at 16,000 RFC for 30 min at 4°C. Pellets were resuspended in 1M NaOH and used for total protein quantification by the Bradford assay (Thermo Scientific, #1856209). Betaine concentrations in the supernatants were measured using a fluorometric betaine assay kit (MyBioSource, MBS779633), according to the manufacturer’s instructions. All values were normalized to total protein content.

To measure intracellular betaine levels in *E. coli*, cultures of *E. coli* OP50, HT115, MG1655, and MKH13 were grown in LB broth at 37 °C with shaking to an OD_600_ of 1.0. Cultures were then transferred to LB medium with or without 300 mM NaCl and incubated for 24 h. Cells were harvested, washed with PBS containing the corresponding NaCl concentrations. Following centrifugation, betaine levels in the supernatants were measured as described above. To determine betaine content in culture media components, Bacto Yeast Extract, Bacto Peptone, and Bacto Tryptone were dissolved at 50 mg/ml in distilled water, centrifuged at 16,000 × g for 10 min at 4 °C, and supernatants were analyzed using the same assay.

### Detergent-insoluble protein fractionation and quantification

Detergent-insoluble protein fractionation was performed based on previously described methods with modifications^19,20^. Synchronized L1 larvae were cultured in S-complete medium containing 20 mM NaCl and *E. coli* OP50, with or without 25 mM betaine or glycerol. Upon reaching the L4 stage, animals were exposed to a final concentration of 400 mM NaCl for 24 h, conditions previously shown to induce widespread protein aggregation^19^. Approximately 5,000 animals per sample were collected, washed twice with M9 buffer, and stored at −80°C until processing.

Frozen worm pellets were resuspended in 250 μL of ice-cold lysis buffer containing 50 mM Tris-HCl (pH 7.5), 100 mM NaCl, 50 mM KCl, 0.5 mM EDTA, 0.5% NP-40, 2 mM PMSF, and 1× protease inhibitor cocktail. An equal volume of 0.5-μm glass beads was added, and animals were homogenized using a bead beater at speed setting 10 for 3 min. Lysates were centrifuged at 300 × g for 5 min at 4°C to remove intact animals and large debris. Protein concentrations in the resulting supernatants were determined using a Bradford assay (Thermo Scientific, #1856209), and samples were normalized to contain equal amounts of total protein.

Following normalization, 10% of each lysate was reserved for total protein analysis, while the remaining 90% was used to isolate detergent-insoluble proteins. Total protein samples were mixed with SDS loading buffer and heated at 95°C for 5 min. The remaining lysates were centrifuged at 14,000 rpm for 20 min at 4°C, and the resulting pellets were washed twice with lysis buffer. Detergent-insoluble proteins were solubilized in buffer containing 8 M urea and 2% SDS overnight at room temperature, followed by incubation with SDS loading buffer at 37°C for 30 min. Equal volumes (20-30 μL) of the prepared total and insoluble protein fractions were separated on 4–15% gradient precast SDS-PAGE gels (Bio-Rad, #4561084) and stained with Coomassie Brilliant Blue. Gel images were analyzed using ImageJ. For each lane, integrated staining intensity was measured after subtraction of the local background intensity. The ratio of detergent-insoluble to total protein staining intensity was calculated for each sample and normalized to the untreated control group to determine relative detergent-insoluble protein accumulation.

### PolyQ35-YFP aggregation assays

Synchronized young adults (1 day post L4) expressing *Punc-54::Q35::YFP*^34^ were transferred to NGM plate containing 500 mM NaCl ± 25 mM betaine or 25 mM glycerol, or to standard NGM plates seeded with *E. coli* OP50. Animals were collected at indicated time points ranging from 30 min to 24 h, immobilized on 2% agarose pads containing 100 mM sodium azide, and imaged using a Zeiss AxioImager Z1 epifluorescence microscope. The number of Q35::YFP aggregates were manually counted in a blinded manner. Aggregates were defined as discrete fluorescent puncta clearly distinguishable from the surrounding diffuse signal^34,38^. To ensure scoring consistency, each image set was counted at least three times by the same observer, with intra-observer variability maintained below 10%. All assays were performed with at least three independent biological replicates. Statistical significance was assessed using two-way ANOVA with Tukey’s multiple comparison or one-way ANOVA with Dunnett’s multiple comparisons test in GraphPad Prism 10.3.1.

### Statistics and Reproducibility

All data are presented as dot plots to clearly illustrate the distribution of individual data points, with statistical elements such as medians and error bars defined in the corresponding figure legends. Sample sizes were not predetermined by statistical methods. In all figures and legends, *n* represents the number of independent biological replicates unless otherwise specified, and the total number of animals analyzed is also indicated. Statistical comparisons were performed using one-way or two-way ANOVA followed by Dunnett’s, Tukey’s, or Sidak’s correction for multiple samples or by unpaired two-tailed Student’s *t*-tests for comparisons between two groups. Exact P-values were indicated in the corresponding graphs. The statistical test used for each experiment is specified in the corresponding figure legend, and exact *P* values are shown in the graphs.

### Data availability

All data are available on Figshare at: https://doi.org/10.6084/m9.figshare.35239852. Additional data and reagents generated in this study are available from the corresponding author, Mark J. Alkema, upon reasonable request.

