## Supplementary Information_Kang et al for "*C. elegans* exploits bacterial osmoadaptation for its own protection"

**Movie 1. Time-lapse recording of a young adult *C. elegans* exposed to 300 mM NaCl.** Upon hypertonic stress, the animal rapidly shrinks and loses motility within minutes. Body volume and motility are gradually restored over the course of approximately 2–3 hours. Playback is accelerated; total recording time is ~150 min.

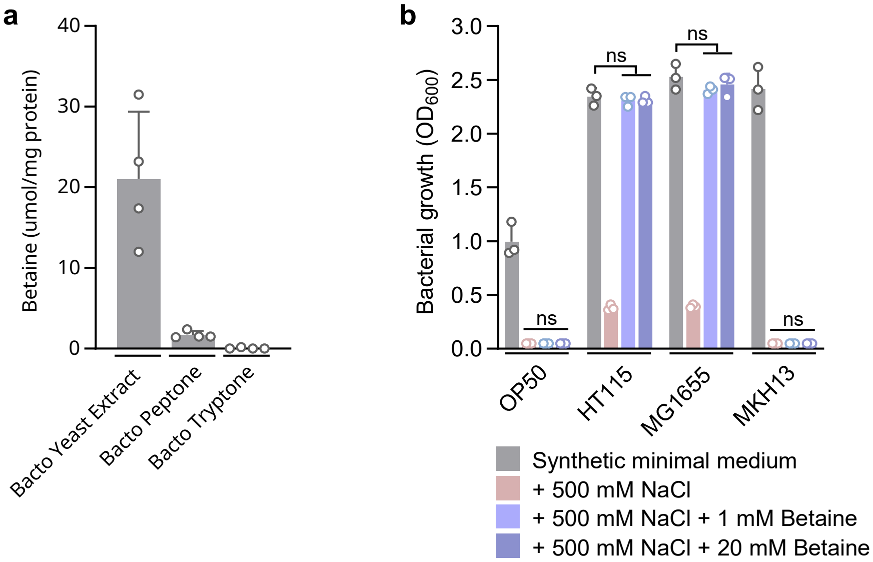


**Extended Data Fig. 1 The effect of bacterial betaine on *C. elegans* development. a,** Quantification of betaine in Yeast extract, Peptone, and Tryptone (mean ± s.d.; n = 4 independent experiments). **b,** Growth of *E. coli* OP50, HT115, MG1655, and MKH13 after 24 h in synthetic minimal medium with the indicated NaCl and betaine concentrations (mean ± s.d.; two-way ANOVA with Dunnett’s multiple comparison).

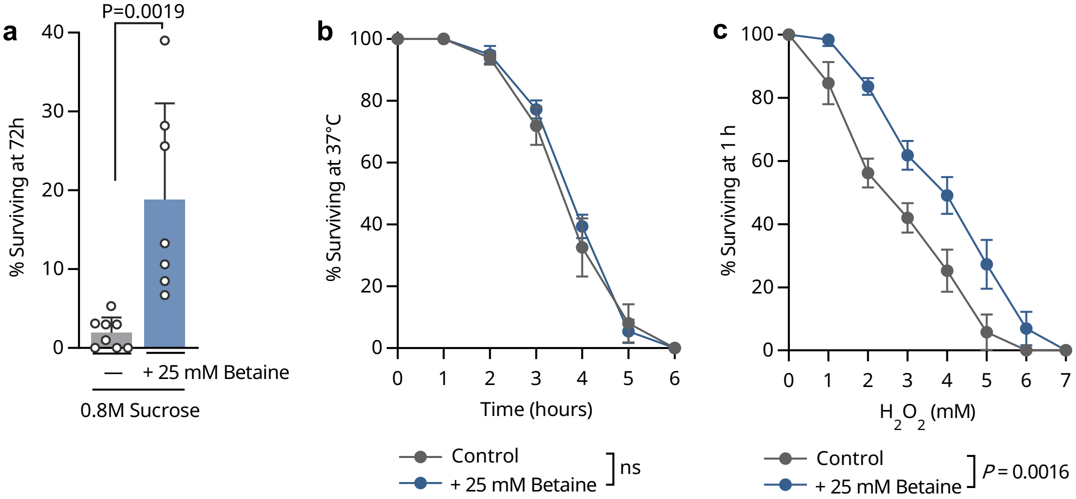


**Extended Data Fig. 2 The effect of betaine supplementation on *C. elegans* stress resistance.** **a,** Survival of wild-type animals fed *E. coli* OP50 ± 25 mM betaine after 72 h on 0.8 M sucrose (mean ± s.d.; unpaired two-tailed Student’s *t*-test). **b,** Survival of wild-type animals fed *E. coli* OP50 ± 25 mM betaine after 1 to 6 h exposure at 37°C (mean ± s.d.; unpaired two-tailed Student’s *t*-test) **c,** Survival of wild-type animals fed *E. coli* OP50 ± 25 mM betaine after 1 h exposure to $H_2O_2$ at the indicated concentrations (mean ± s.d.; unpaired two-tailed Student’s *t*-test)

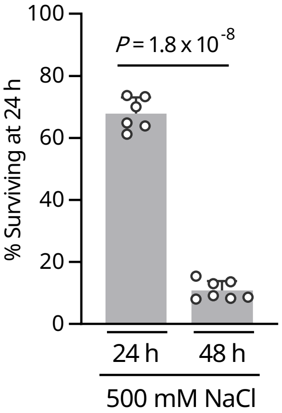


**Extended Data Fig. 3** Survival of wild-type animals raised on *E. coli* OP50 for 24 h or 48 h at 500 mM NaCl. After 24 h or 48 h arrested L1 larvae were transferred to standard NGM plate (50 mM NaCl) seeded with OP50, and survival was assessed after 24 h (mean ± s.d.; unpaired two-tailed Student’s *t*-test). Data are from three independent experiments.

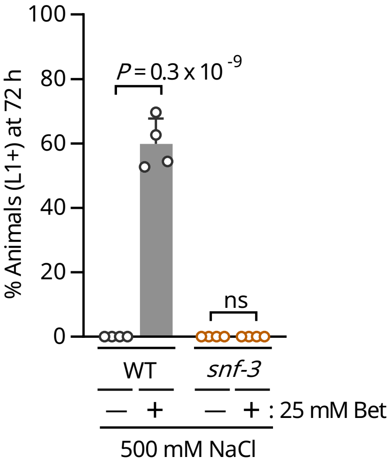


**Extended Data Fig. 4** Percentage of wild-type and *snf-3* mutants fed *E. coli* OP50 ± 25 mM betaine that reached beyond the L1 stage (L1+) after 72 h at 500 mM NaCl (mean ± s.d.; two-way ANOVA with Tukey’s multiple comparison).
